# A *phtcp*-deficient live attenuated *Ehrlichia chaffeensis* vaccine confers cross-protection against two genetically distinct human clinical isolates

**DOI:** 10.64898/2026.11.29.770090

**Authors:** Dominica Ferm, Jonathan Ferm, Alexandra Burne, Liliana F. Crosby, Ian M. Stoll, Perle Latré de Laté, Huitao Liu, Deepika Chauhan, Samir Elqaidi, Suhasini Ganta, Jodi L. McGill, Roman R. Ganta

## Abstract

Human monocytic ehrlichiosis (HME), caused by the tick-borne bacterium *Ehrlichia chaffeensis*, represents a growing public health concern and also causes canine infections. Managing this zoonotic disease requires effective preventive strategies that bridge human and animal health interfaces. Using a physiologically relevant canine infection model, we previously demonstrated that an *Ehrlichia chaffeensis* mutant with an inactivated phage head-to-tail connector protein gene (*phtcp*) serves as a highly efficacious modified live attenuated vaccine (MLAV), providing long-term protection against homologous Arkansas strain challenges introduced intravenously or via infected ticks. Whether this protection extends to genetically distinct clinical isolates was unknown. Here, we evaluated cross-protection in the canine model against two virulent human clinical isolates, Wakulla and Heartland. Over a five-week post-challenge assessment using culture and molecular testing, unvaccination control dogs receiving Wakulla or Heartland isolate infection developed frequent, detectable bacteremia and clinical signs including ear rash, conjunctival injection, intermittent fever, and weight loss, accompanied by elevated IFN-γ expression. In contrast, vaccination groups receiving infections with Wakulla or Heartland isolate exhibited significantly reduced systemic bacterial loads, markedly milder clinical disease, robust pathogen-specific IgG responses dominated by the Th1-associated IgG2 subclass, and an absence of acute IFN-γ spikes following challenge with either isolate. These findings demonstrate that *phtcp*-MLAV-induced immune memory extends beyond the homologous Arkansas strain to heterologous human isolates, underscoring the translational value of the canine model in advancing a One Health vaccine strategy against emerging tick-borne zoonoses.

## INTRODUCTION

Zoonotic tick-borne diseases continue to emerge in the USA and many parts of the world (1–4). They include human monocytic ehrlichiosis (HME), caused by *Ehrlichia chaffeensis*, which is among the most frequently reported tick-borne diseases in the USA (1, 5–7). *E. chaffeensis* is transmitted primarily by the lone star tick *Amblyomma americanum* (8, 9). The geographic range of this vector spans most of the southeastern, eastern, and midwestern regions of the USA (8–10). *E. chaffeensis* infections are commonly reported throughout these regions (1, 11). The dog is an incidental host capable of acquiring *E. chaffeensis* infection and developing a similar monocytic ehrlichiosis, while serving as the sentinel host for the infection (11). HME is characterized by non-specific flu-like symptoms and persistent fever, which often require long hospitalizations (1). If left untreated, HME can progress to a life-threatening condition with kidney, liver, heart, respiratory, and neurological complications (12–14). Overall fatalities are reported in about 3% of cases, with higher risks among individuals with compromised immunity, those undergoing chemotherapy, organ transplant recipients, the elderly, and children (1). Furthermore, a recent systematic review estimated that severe HME cases carry an overall case fatality rate of 11.6%, differing between immunocompetent (9.9%) and immunocompromised (16.3%) patients (15). Treatment of *E. chaffeensis* infections is limited to doxycycline, and currently, there is no vaccine to prevent disease progression in either people or dogs (16, 17).

We previously reported a functional disruption mutation in the gene *ECH_0660,* which encodes for the phage head-to-tail connector protein (phtcp) in the *E. chaffeensis* Arkansas isolate that exhibits attenuated growth i*n vivo* within the incidental canine host and the natural reservoir host (white-tailed deer) (18). Furthermore, prior infection with this mutant induces robust cellular and humoral immunity and serves as a modified live attenuated vaccine (MLAV), offering protection to dogs against tick-transmitted and intravenous wild-type challenges with the homologous Arkansas isolate for up to one year (18–21). Further molecular characterization suggested that the functional Phtcp is required for the bacterial homeostasis supporting zinc and iron acquisition (22). Targeted gene deletion of *phtcp* homologs in the closely related species, *Ehrlichia canis* and *Anaplasma marginale*, similarly served as MLAV in providing protection against wild-type infection challenges in the canine and bovine hosts, respectively (23–25).

Our previous genetic mapping studies of 10 human *E. chaffeensis* isolates provided foundational insights into genetic divergence among strains of the pathogen responsible for causing HME (26). In the current study, we evaluated the efficacy of the Arkansas isolate-derived MLAV against two genetically distinct virulent human isolates, Heartland and Wakulla. The data demonstrate that MLAV immunization confers robust protection against both virulent isolates, substantially reducing clinical disease in the canine model. Conversely, all unvaccination group dogs progressed to active clinical disease following challenge with either Heartland or Wakulla isolate infection, exhibiting pyrexia, weight loss, rashes, and conjunctival injection.

## MATERIALS AND METHODS

### *In vitro* cultivation of wild-type and mutant *E. chaffeensis*

Arkansas, Heartland, and Wakulla *E. chaffeensis* isolates and the *phtcp* mutant Arkansas isolate were cultivated in the canine macrophage cell line (DH82) as previously described (27).

### Vaccine preparation

Live *phtcp*-mutant culture was prepared to serve as modified live attenuated vaccine (MLAV) as previously described (20). Briefly, cultures of the mutant from two T-75 flasks were harvested when infection in the macrophage cell cultures reached ∼90%, as assessed by light microscopy of prepared polychromatic-stained slides as described elsewhere (20). The culture was washed three times with sterile phosphate-buffered saline (PBS), and the final culture pellet was resuspended in 1X PBS to obtain 2.6×10^8^ cultured-derived organisms in sterile 1 x PBS per mL, as assessed by qPCR, and kept on ice until used for immunizations.

### Canine Immunization and subsequent wild-type infection

The study protocol was approved by the University of Missouri’s Animal Care and Use Committee and executed as per compliance with the Public Health Service policy on the humane care and use of laboratory animals and the U.S. Department of Agriculture’s Animal Welfare Act and Animal Welfare Regulations (https://olaw.nih.gov/policies-laws/phs-policy.htm). Purpose-bred laboratory-reared and specific pathogen-free beagle dogs of both sexes of about one year of age were obtained from a USDA-approved Class A vendor. All dogs were kept to acclimate to the climate-controlled indoor laboratory environment for two weeks. During this time, blood samples in EDTA tubes were collected to confirm that all dogs had no current or past exposure to *Ehrlichia* and *Anaplasma* infections. The analysis was performed by subjecting DNA recovered from blood to species-specific PCR targeting the 16S rRNA region (28). Further, plasma samples were assessed by ELISA and confirmed to be negative for *Ehrlichia*-specific antibodies (20, 29). The animals were then divided into five groups, each having 2-3 males and 2-3 females per group. The immunization protocol and wild-type *E. chaffeensis* infection challenge dose details were followed as previously described, with each dog receiving 1 ml of the MLAV *phtcp* mutant (19). Similarly, Groups 1, 2, and 3 received 1 mL of sterile 1x PBS during the trial period and served as unvaccination control group. Wild-type infection challenges were performed on day 29 post-vaccination. Group 1 was challenged with Arkansas (0.225 × 10^8^ organisms in 1 mL PBS); groups 2 and 4 were challenged with Heartland (0.75 × 10^8^ organisms in 1 mL PBS); and groups 3 and 5 were challenged with Wakulla (1.25 × 10^8^ organisms in 1 mL PBS) wild-type strain infection. Vaccinations and infection challenges were administered intravenously (IV). All five groups of dogs were followed for five weeks to assess body temperatures, weight changes, and Blood samples collected in EDTA tubes (2 mL) twice a week for the first two weeks, and once weekly thereafter, were analyzed for complete blood count (CBC) using a veterinary hematology analyzer (IDEXX ProCyte Dx), PCR, and for serology to determine *E. chaffeensis-*specific IgG response, as previously described (20, 29).

### Detection of *E. chaffeensis* in blood by molecular methods and culture recovery

Genomic DNA was extracted from buffy coats of blood collected at time points post-vaccination and post-infection during the study using the DNeasy Blood and Tissue DNA isolation kit (Qiagen, Germantown, MD, USA). Genomic DNA was used to detect circulating *phtcp* mutants within the two vaccination groups (Groups 4 and 5), and wild-type following challenge in all five groups by PCR. Primers were designed to target the genomic upstream and downstream regions of the *phtcp* mutation, (*ECH_0660*), spanning *ECH_0659* (RRG1636: 5’ ACTAGATGAATTTGACTATACAATTGATG) and *ECH_0661(*RRG1639: 5’ TAGTGCATATGCAATTTCATTGTG) as indicated in (30). Simultaneously, the nested PCR assay targeting the *p28-Omp14* gene, as previously described (4, 5), was used to detect the presence of wild-type *E. chaffeensis* and mutant DNA in blood following wild-type infection challenges. Similarly, RNA was extracted from 250 µL EDTA blood samples resuspended in 750 µL TRIzol collected at various time points and used to perform a reverse transcription polymerase chain reaction (RT-PCR) assay targeting the 16S rRNA as described previously (28).

For culture recovery, 4 mL of EDTA blood was collected from all dogs on day 10 post-wild-type challenge. Buffy coats were isolated and treated with red blood cell (RBC) lysis buffer as previously described (19, 29), and the resulting cell pellets were resuspended in 500 µL of sterile 1× PBS and inoculated into confluent monolayer of DH82 cell culture in a T25 flask. Cultures were monitored for infection twice weekly and culture positives for some uninfection group animals as early as three weeks. Nonetheless, all cultures were monitored for up to 6 weeks. Culture monitoring was assessed by transferring 200 µL of culture onto a slide via Cytospin (19), similarly 200 µL aliquots were assayed by PCR for the presence of mutant and/or wild-type *E. chaffeensis*.

### Assessment of IgG response by ELISA

Whole-cell *E. chaffeensis* antigens were prepared from host cell-free Arkansas, Heartland, and Wakulla strain cultures as previously described (29). These antigens were used to test for the development of bacterial antigen-specific total IgG responses and IgG1 and IgG2 isotypes using plasma samples collected weekly throughout the study. The enzyme-linked immunosorbent assay (ELISA) was performed as we described earlier (19).

### Peripheral blood mononuclear cell (PBMC) preparation

Blood samples were collected from dogs at various time points in 8 mL sodium citrate cell preparation tubes (CPT) (BD Biosciences, San Jose, CA, USA) prior to initiating the study, on days 7 and 14 post-vaccination and post-wild-type challenges. The samples were centrifuged at 1500 x g for 30 minutes at room temperature, and the separated cells were mixed and shipped overnight on cold packs to Iowa State University for use in PBMC analysis. The subsequent PBMC stimulation assays and determination of IFN-γ expression were carried out as previously described (20).

### Doxycycline treatment

At the end of the study, on day 63, all dogs in all groups received doxycycline at 10mg/kg orally every 24 hours for 28 consecutive days, as per the Merck Veterinary Manual. Subsequently, blood samples collected on day 37 post-doxycycline treatment were assessed by PCR to verify that all dogs cleared *E. chaffeensis*.

### Xenodiagnosis

To ensure clearance of *E. chaffeensis* infection post-doxycycline treatment, one dog from each of the five groups was randomly selected and subjected to naïve tick feeding for 7 days (20 males and 5 females each for *Amblyomma americanum* and *Dermacentor variabilis,* with a total of 50 ticks per dog) (31). Genomic DNA was isolated for evaluation by PCR to determine the presence of *E. chaffeensis,* as previously described (19).

### Statistical Analysis

Statistical analyses were performed using Graphpad Prism 11 Software (La Jolla, CA, USA), employing one-way and two-way ANOVA tests, along with t-tests, to detect differences among the various dog groups following mutant infections and wild-type infection challenges.

## RESULTS

### E. chaffeensis MLAV immunization offers protection against wild-type E. chaffeensis human isolates of Heartland or Wakulla

Five groups of dogs of both sexes (n = 5 per group) were used in this study to assess the MLAV protection against heterologous strain infection challenges with two *E. chaffeensis* isolates: Heartland and Wakulla, both of which originated from human patients with HME (26). Groups 1, 2, and 3 received sterile PBS only during the vaccination phase to serve as unvaccination group for comparison with the two vaccination groups (Groups 4 and 5). The two vaccination groups received an MLAV derived from the *E. chaffeensis* Arkansas isolate and were challenged with Heartland (Group 4) or Wakulla (Group 5) isolate cultures one month post-vaccination. Simultaneously, the unvaccination Groups 1, 2, and 3 were challenged with Arkansas, Heartland, and Wakulla, respectively. None of the dogs in either the PBS control groups (Groups 1–3) or the MLAV-vaccination groups (Groups 4 and 5) developed fever or other clinical signs during the one-month post-vaccination period. Similarly, following vaccination, none of the vaccination group animals in Groups 4 and 5 tested positive for *E. chaffeensis* when assessed by PCR for DNA recovered from blood samples collected over four weeks of assessment (Table 1). However, a more sensitive RT-PCR assay detected three animals in each of Groups 4 and 5 receiving MLAV as positives between day 3 and 10 (Table 2). Following infection challenges, dogs in the unvaccination groups frequently tested positive for wild-type *E. chaffeensis* starting from day 3 post-infection (30–100% positivity rates), independent of the infection assessment by PCR and culture recovery or RT-PCR (Tables 3 and 4, respectively). While all samples collected from different days post-infection were assessed by PCR, the culture recovery assay was only performed for samples collected on day 10 post-infection (Table 3); the RT-PCR assay performed similarly to PCR (Table 4). All dogs from the vaccination groups tested negative for wild-type bacterial DNA by PCR, except for one dog in Group 4 challenged with Heartland, which tested positive on day 28 post-infection (Table 3). Two vaccination group dogs receiving wild-type infection also tested positive by RT-PCR from this group (days 7 and 28 post-infection). Three unvaccination group dogs following wild-type infection with the Heartland isolate tested positive on similar days by the more sensitive RT-PCR assay (Table 4). Three dogs from the Wakulla infection group following vaccination tested positive occasionally by RT-PCR, with one each testing positive on day 3, another on days 14 and 21, and the last on day 28 post-infection (Table 4). Independent of PCR method, vaccination groups following wild-type infections had an 11-14% positivity rate. Bacteremia was assessed by PCR, culture recovery, or RT-PCR (Tables 3 and 4 and Fig 1). Bacteremia was significantly different between vaccination vs unvaccination groups receiving infection when assessed by PCR (p ≤ 0.05) for both Heartland and Wakulla; similarly, significant differences (p = 0.0002) were observed by RT-PCR for Wakulla challenge between unvaccination and vaccination groups (Fig 1). Consistent with these results, we have seen culture positives only for unvaccination group dogs receiving wild-type E. chaffeensis, independent of the isolates used, but not in vaccination group animals.

**Figure 1:**
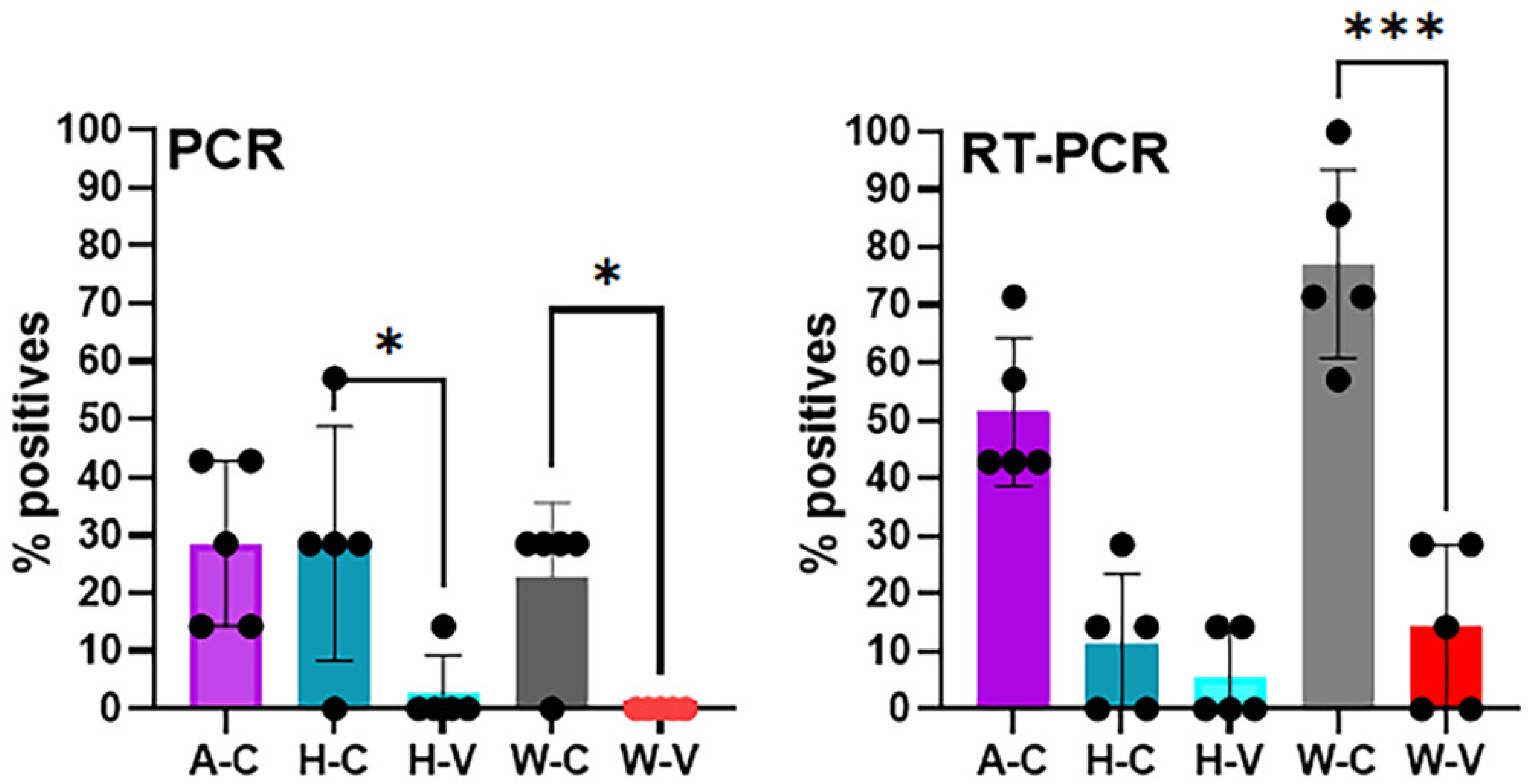
Vaccination with MLAV significantly reduced systemic *E. chaffeensis* infection. Genomic DNA and RNA isolated from EDTA blood collected at various time points after wild-type infection were assessed by PCR and RT-PCR methods. The percentage of sample positives was calculated from positive results relative to all time-point samples assessed for the five groups: the unvaccination infection control groups Arkansas challenge (A-C), Heartland challenge (H-C), and Wakulla challenge (W-C), and the two MLAV groups receiving infection challenges with Heartland (H-V) and Wakulla (W-V). A significant reduction in the percent PCR positives in vaccine groups was evident compared to unvaccination infection controls when challenged with wild-type Heartland (p=0.0440) or Wakulla (p=0.0161). Similarly, a significant drop in RT-PCR positives was evident for the vaccination group receiving Wakulla infection (*p*=0.0002). Statistical differences among groups were assessed using Welch’s t-test or ordinary one-way ANOVA.

**Table 1.** *E. chaffeensis* mutant infection assessment in the canine host by PCR.

| PCR | Dog ID | Days post-infection |  |  |  |  |  |  |
|  |  | 0 | 3 | 7 | 10 | 14 | 21 | 28 |
|---|---|---|---|---|---|---|---|---|
| Group 1: uninfected control group | DBG (F) | - | ND | ND | ND | ND | ND | - |
|  | FRG (F) | - | ND | ND | ND | ND | ND | - |
|  | JRI (F) | - | ND | ND | ND | ND | ND | - |
|  | FLH (M) | - | ND | ND | ND | ND | ND | - |
|  | IGH (M) | - | ND | ND | ND | ND | ND | - |
| Group 2: uninfected control group | DDG (F) | - | ND | ND | ND | ND | ND | - |
|  | GJG (F) | - | ND | ND | ND | ND | ND | - |
|  | JTI (F) | - | ND | ND | ND | ND | ND | - |
|  | FUH (M) | - | ND | ND | ND | ND | ND | - |
|  | QXJ (M) | - | ND | ND | ND | ND | ND | - |
| Group 3: uninfected control group | DRG (F) | - | ND | ND | ND | ND | ND | - |
|  | GXG (F) | - | ND | ND | ND | ND | ND | - |
|  | DPH (M) | - | ND | ND | ND | ND | ND | - |
|  | GEH (M) | - | ND | ND | ND | ND | ND | - |
|  | KLJ (M) | - | ND | ND | ND | ND | ND | - |
| Group 4: MLAV group | DTG (F) | - | - | - | - | - | - | - |
|  | HOG (F) | - | - | - | - | - | - | - |
|  | EXH (M) | - | - | - | - | - | - | - |
|  | GFH (M) | - | - | - | - | - | - | - |
|  | KOJ (M) | - | - | - | - | - | - | - |
| Group 5: MLAV group | FAG (F) | - | - | - | - | - | - | - |
|  | HQG (F) | - | - | - | - | - | - | - |
|  | EYH (M) | - | - | - | - | - | - | - |
|  | HWJ (M) | - | - | - | - | - | - | - |
|  | JLJ (M) | - | - | - | - | - | - | - |

+ or – refer to PCR positives and negatives, respectively. M and F refer to Male and Female, respectively. ND means the assay was not performed.

**Table 2.** *E. chaffeensis* mutant infection assessment in the canine host by RT-PCR.

| RT-PCR | Dog ID | Days post-vaccination |  |  |  |  |  |  |
|  |  | 0 | 3 | 7 | 10 | 14 | 21 | 28 |
|---|---|---|---|---|---|---|---|---|
| Group 1: uninfected control group | DBG (F) | - | ND | ND | ND | ND | ND | - |
|  | FRG (F) | - | ND | ND | ND | ND | ND | - |
|  | JRI (F) | - | ND | ND | ND | ND | ND | - |
|  | FLH (M) | - | ND | ND | ND | ND | ND | - |
|  | IGH (M) | - | ND | ND | ND | ND | ND | - |
| Group 2: uninfected control group | DDG (F) | - | ND | ND | ND | ND | ND | - |
|  | GJG (F) | - | ND | ND | ND | ND | ND | - |
|  | JTI (F) | - | ND | ND | ND | ND | ND | - |
|  | FUH (M) | - | ND | ND | ND | ND | ND | - |
|  | QXJ (M) | - | ND | ND | ND | ND | ND | - |
| Group 3: uninfected control group | DRG (F) | - | ND | ND | ND | ND | ND | - |
|  | GXG (F) | - | ND | ND | ND | ND | ND | - |
|  | DPH (M) | - | ND | ND | ND | ND | ND | - |
|  | GEH (M) | - | ND | ND | ND | ND | ND | - |
|  | KLJ (M) | - | ND | ND | ND | ND | ND | - |
| Group 4: (MLAV) | DTG (F) | - | - | + | + | - | - | - |
|  | HOG (F) | - | - | + | - | - | - | - |
|  | EXH (M) | - | - | - | - | - | - | - |
|  | GFH (M) | - | + | - | - | - | - | - |
|  | KOJ (M) | - | - | - | - | - | - | - |
| Group 5: (MLAV) | FAG (F) | - | + | + | + | - | - | - |
|  | HQG (F) | - | - | - | - | - | - | - |
|  | EYH (M) | - | - | - | - | - | - | - |
|  | HWJ (M) | - | + | + | - | - | - | - |
|  | JLJ (M) | - | + | + | - | - | - | - |

+ or – refer to RT-PCR positives and negatives, respectively. M and F refer to Male and Female, respectively. ND means the assay was not performed.

**Table 3.** Wild-type *E. chaffeensis* strain infection assessment by PCR.

| PCR | Dog ID | Days post-wild-type infection challenge |  |  |  |  |  |  |  | Days post-doxycycline |
|  |  | 0 | 3 | 7 | 10 | 14 | 21 | 28 | 35 | 37 |
|---|---|---|---|---|---|---|---|---|---|---|
| Group 1: Control challenged with wild-type *E.chaffeensis* Arkansas | DBG (F) | - | - | - | +(C) | - | - | - | - | - |
|  | FRG (F) | - | + | - | +(C) | - | - | - | + | - |
|  | JRI (F) | - | - | - | - | + | - | + | - | - |
|  | FLH (M) | - | - | - | - | - | + | - | - | - |
|  | IGH (M) | - | - | - | + | - | - | + | + | - |
| Group 2: Control challenged with wild-type *E.chaffeensis* Heartland | DDG (F) | - | - | - | - | - | - | - | - | - |
|  | GJG (F) | - | - | - | +(C) | + | - | - | - | - |
|  | JTI (F) | - | - | + | +(C) | + | - | + | - | - |
|  | FUH (M) | - | - | + | + | - | - | - | - | - |
|  | QXJ (M) | - | - | - | +(C) | + | - | - | - | - |
| Group 3: Control challenged with wild-type *E.chaffeensis* Wakulla | DRG (F) | - | - | - | +(C) | + | - | - | - | - |
|  | GXG (F) | - | - | - | +(C) | - | - | + | - | - |
|  | DPH (M) | - | - | - | - | - | - | - | - | - |
|  | GEH (M) | - | - | - | +(C) | + | - | - | - | - |
|  | KLJ (M) | - | - | + | +(C) | - | - | - | - | - |
| Group 4: MLAV challenged with wild-type *E.chaffeensis* Heartland | DTG (F) | - | - | - | - | - | - | - | - | - |
|  | HOG (F) | - | - | - | - | - | - | - | - | - |
|  | EXH (M) | - | - | - | - | - | - | - | - | - |
|  | GFH (M) | - | - | - | - | - | - | - | - | - |
|  | KOJ (M) | - | - | - | - | - | - | + | - | - |
| Group 5: MLAV followed by wild-type *E.chaffeensis* Wakulla | FAG (F) | - | - | - | - | - | - | - | - | - |
|  | HQG (F) | - | - | - | - | - | - | - | - | - |
|  | EYH (M) | - | - | - | - | - | - | - | - | - |
|  | HWJ (M) | - | - | - | - | - | - | - | - | - |
|  | JLJ (M) | - | - | - | - | - | - | - | - | - |

+ or – refer to PCR positives and negatives, respectively, and C refers to culture positives. M and F refer to Male and Female, respectively.

**Table 4.** Wild-type *E. chaffeensis* strain infection assessment by RT-PCR.

| RT-PCR | Dog ID | Days post-wild-type infection challenge |  |  |  |  |  |  |  |
|  |  | 0 | 3 | 7 | 10 | 14 | 21 | 28 | 35 |
|---|---|---|---|---|---|---|---|---|---|
| Group 1: Control challenged with wild-type *E.chaffeensis* Arkansas | DBG (F) | - | + | + | - | - | - | + | - |
|  | FRG (F) | - | + | + | + | - | - | - | - |
|  | JRI (F) | - | + | + | + | + | - | - | - |
|  | FLH (M) | - | + | + | + | + | + | - | - |
|  | IGH (M) | - | + | - | + | + | - | - | - |
| Group 2: Control challenged with wild-type *E. chaffeensis* Heartland | DDG (F) | - | - | - | - | - | + | - | - |
|  | GJG (F) | - | - | - | - | - | - | - | - |
|  | JTI (F) | - | - | - | - | - | - | - | - |
|  | FUH (M) | - | - | + | - | - | + | - | - |
|  | QXJ (M) | - | - | + | - | - | - | - | - |
| Group 3: Control challenged with wild-type *E. chaffeensis* Wakulla | DRG (F) | - | + | + | + | + | + | - | - |
|  | GXG (F) | - | - | + | + | - | - | + | + |
|  | DPH (M) | - | + | + | + | + | + | - | - |
|  | GEH (M) | - | + | + | + | + | + | + | + |
|  | KLJ (M) | - | + | + | - | + | + | - | + |
| Group 4: MLAV challenged with wild-type *E. chaffeensis* Heartland | DTG (F) | - | - | - | - | - | - | + | - |
|  | HOG (F) | - | - | - | - | - | - | - | - |
|  | EXH (M) | - | - | - | - | - | - | - | - |
|  | GFH (M) | - | - | + | - | - | - | - | - |
|  | KOJ (M) | - | - | - | - | - | - | - | - |
| Group 5: MLAV followed by wild-type *E.chaffeensis* Wakulla | FAG (F) | - | - | - | - | - | - | - | - |
|  | HQG (F) | - | - | - | - | - | - | - | - |
|  | EYH (M) | - | + | - | - | - | - | - | - |
|  | HWJ (M) | - | - | - | - | - | - | + | - |
|  | JLJ (M) | - | - | - | - | + | + | - | - |

+ or – refer to RT-PCR positives and negatives, respectively. M and F refer to Male and Female, respectively.

### Clinical signs observed following wild-type infection

Following wild-type infection challenges, nearly all animals developed varying degrees of rashes on the ears and conjunctival injection (bloodshot eyes) starting from day 3 post-infection, with some animals having the signs persist throughout the study assessment period and progress over time (Table 5). Rashes (Fig 2 left panel) and conjunctival injections (Fig 2 right panel) were more prominent in unvaccination dogs infected with the Wakulla isolate (Group 3), although statistically not significant (Fig 2) when assessed using Otitis index score 3 (OTIS3), which ranges from 0 (normal) to 3 (severe) (32) and conjunctival injection scoring of 0 (normal) to 3 (severe injection/hyperemia) (33).

**Figure 2:**
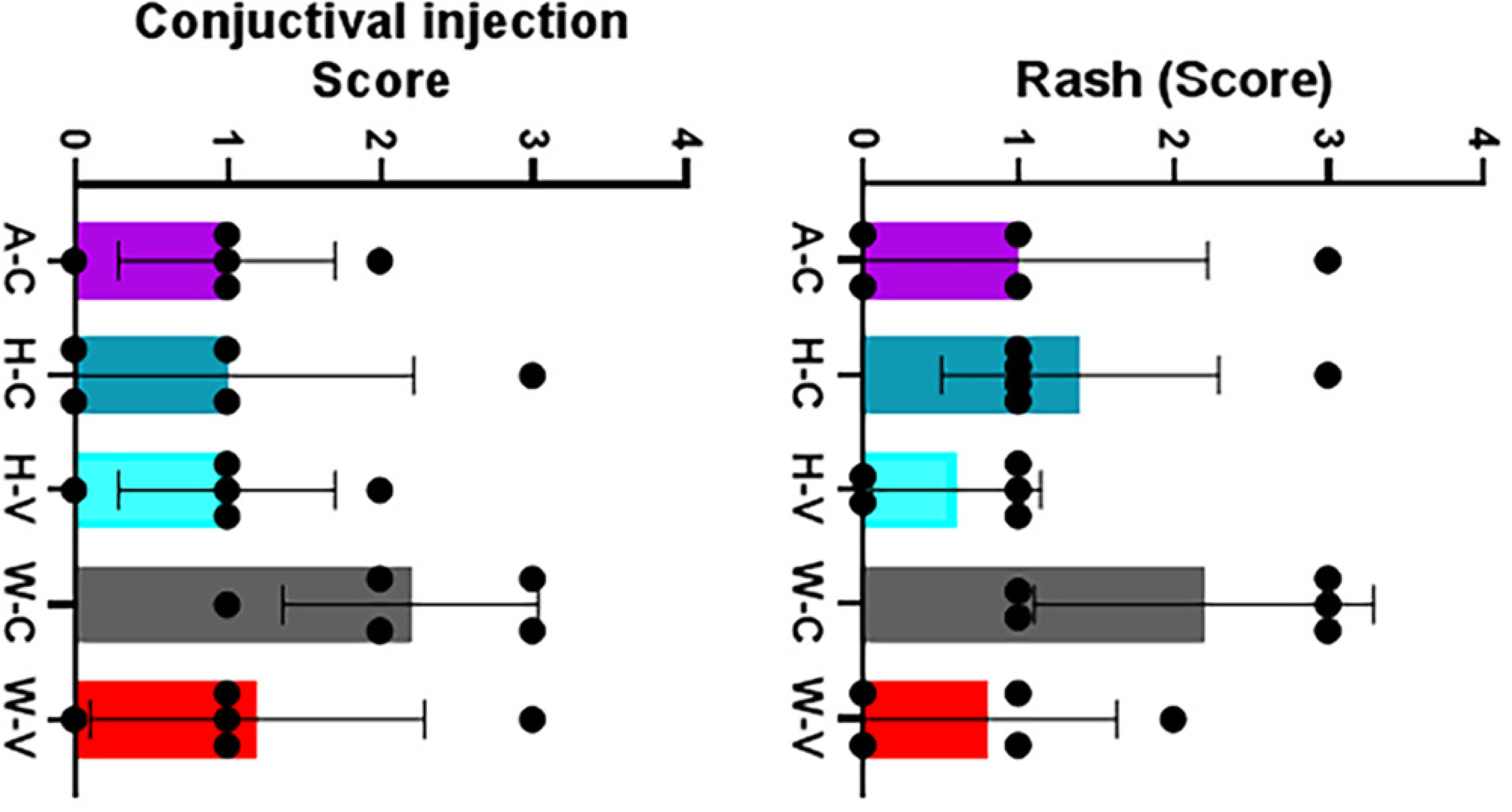
Clinical signs observed following wild-type infection challenges. Ear rashes (top panel) and conjunctival injections (bottom panel) were observed across groups at varying degrees and scored on a 0-3 scale, with 0 (no rash or hyperemia), 1 (mild), 2 (moderate), and 3 (severe), as indicated by OTIS3 or conjunctival injection scoring. Unvaccination group dogs challenged with Wakulla (W-C) had more prominent ear rashes and conjunctival injection than the other unvaccination groups receiving Arkansas challenge (A-C), Heartland challenge (H-C), and the vaccination groups receiving Heartland (H-V) and Wakulla (W-V). However, due to high variability, we did not find the data to be significant either for rashes or conjunctival injections for vaccination vs unvaccination groups receiving infections.

**Table 5.** Clinical signs observed following challenges with different wild-type strains.

| Group | Dog ID (Sex) | Days post wild-type challenge<br>(clinical signs observed) |
|---|---|---|
| Group 1: Control challenged with wild-type *E.chaffeensis* Arkansas | DBG (F) | 3 dpc (Mild ear rashes),7,10,35dpc (mild bloodshot eyes) |
|  | FRG (F) | 3-35 dpc (rashes on ears progressed to pronounced over time), 3, 7-14,35 dpc (bloodshot eyes) |
|  | JRI (F) | Normal |
|  | FLH (M) | 4,6-14 dpc (mild bloodshot eyes), 5 dpc (mild ear rashes) |
|  | IGH (M) | 3-10,21,35 dpc (mild bloodshot eyes) |
| Group 2: Control challenged with wild-type *E. chaffeensis* Heartland | DDG (F) | 5,35 dpc (mild ear rushes), |
|  | GJG (F) | 3-10 dpc (mild ear rushes) 7,35 dpc (mild bloodshot eyes) |
|  | JTI (F) | 3-5 dpc (mild ear rushes) |
|  | FUH (M) | 4,10 dpc (mild ear rushes), 10,35 dpc (mild bloodshot eyes) |
|  | QXJ (M) | 3-4,14,21-35 dpc (rashes on ears progressed to pronounced over time),21-35 dpc (pronounced bloodshot eyes), 14 dpc (cracked bleeding paw pads with no prior history of injury), 21 dpc (rough hair coat) |
| Group 3: Control challenged with wild-type *E. chaffeensis* Wakulla | DRG (F) | 3-35 dpc (bloodshot eyes progressed to pronounced over time), 3-35 dpc (rashes on ears progressed to pronounced over time), 7-35 dpc (diffused redness on the ears with flushed gums) |
|  | GXG (F) | 4-14,35 dpc (bloodshot eyes), 35 dpc (mild rashes on ears) |
|  | DPH (M) | 3-35 dpc (pronounced bloodshot eyes, pronounced rashes on the ears, widespread redness on the ears, and flushed gums) |
|  | GEH (M) | 3-35 dpc (diffuse redness on ears), 4-35 dpc (rashes on ears), and 6-21 dpc (bloodshot eyes) |
|  | KLJ (M) | 4-10 dpc (mild ear rashes), 35 dpc (mild bloodshot eyes) |
| Group 4: MLAV challenged with Wild-type *E. chaffeensis* Heartland | DTG (F) | 3-35 dpc (milder bloodshot eyes) |
|  | HOG (F) | 3-29 dpc (milder rashes on ears), 3-29 dpc (bloodshot eyes) |
|  | EXH (M) | 3 dpc (few rashes on ears), 5,10,14 dpc (milder bloodshot eyes) |
|  | GFH (M) | 5-14 dpc (milder bloodshot eyes), 4-5 dpc (few rashes on ears) |
|  | KOJ (M) | 3-35 dpc (milder bloodshot eyes) |
| Group 5: MLAV followed by Wild-type *E.chaffeensis* Wakulla | FAG (F) | 5-35 dpc (mild bloodshot eyes) |
|  | HQG (F) | 3-35 dpc (bloodshot eyes progressed to pronounced over time), 7-35 dpc (rashes on ears), 29 dpc (flashed gums) |
|  | EYH (M) | 3-14 dpc (milder rashes on the ears), 5-14 dpc (mild bloodshot eyes) |
|  | HWJ (M) | Normal |
|  | JLJ (M) | 4,6-14 dpc (mild bloodshot eyes), 4,7,35 dpc (few rashes on the ears) |

“dpc “indicates days post-challenge, while M and F refer to Male and Female, respectively.

Post-challenge with the Heartland isolate, both unvaccination (Group 2) and MLAV-vaccination (Group 4) dogs showed initial weight loss during the first 14 days, after which point the vaccination group dogs recovered significantly compared to the unvaccination groups (Fig 3A). An unvaccination group receiving Wakulla isolate infection (Group 3) lost significantly more weight compared to MLAV-vaccination dogs challenged with Wakulla (Group 5) (Fig 3B). Weights of all dogs from all five groups were compared (Fig 3C); we observed that the Arkansas isolate infection group (Group 1) had steady weight gain similar to vaccination group dogs in Groups 4 and 5.

**Figure 3:**
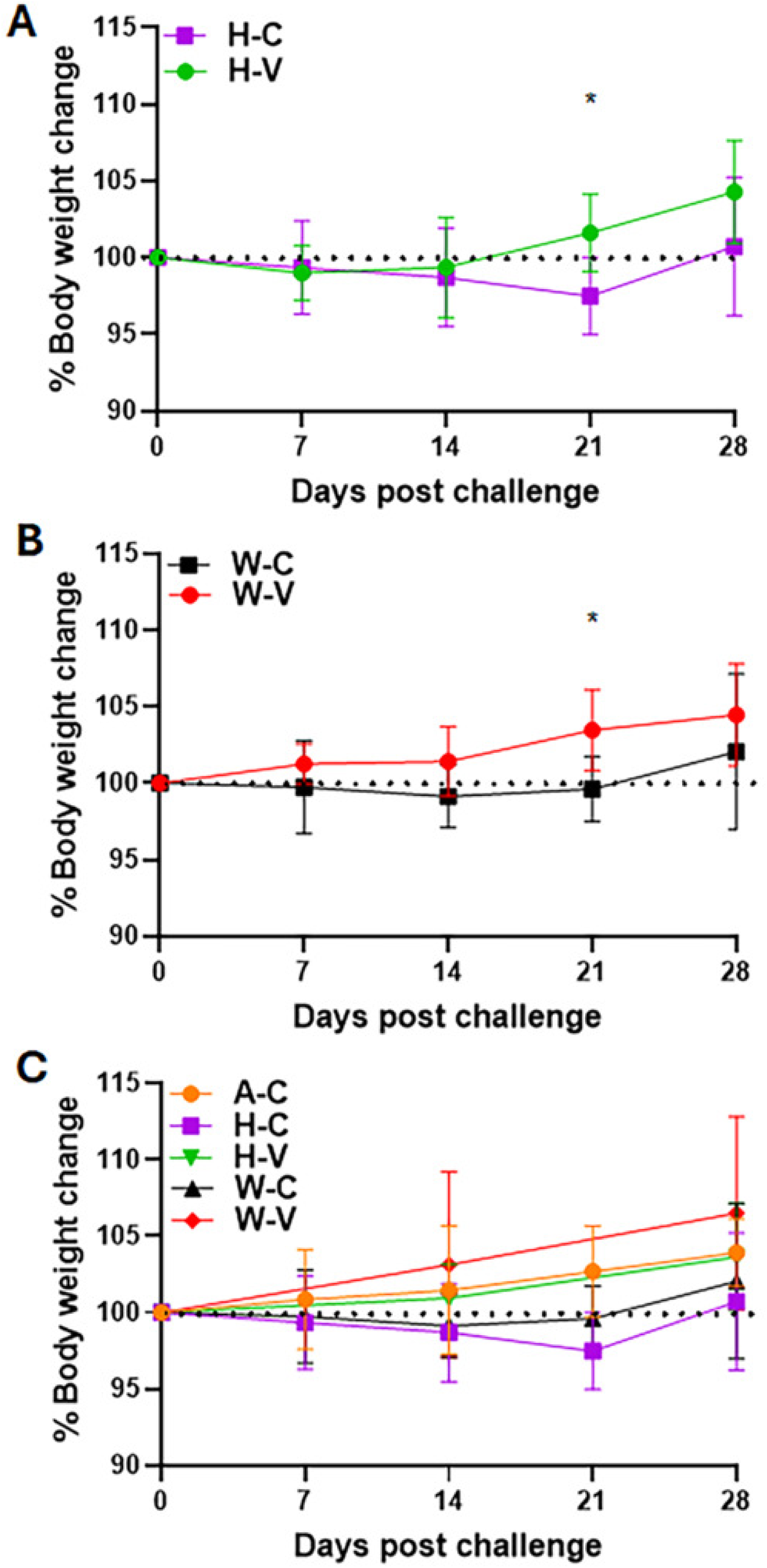
Weight changes assessment following vaccination and after wild-type infection challenges. Animal weights were measured weekly following wild-type infection challenges. Percentage of weight losses or weight gains were estimated and compared between vaccination and unvaccination groups. A) MLAV group receiving Heartland infection (H-V) (Group 4) had initial weight loss that was similar to its control group up to day 14 post-infection (H-C) (Group 2); subsequently, vaccinees began to gain significantly more weight (*p*=0.0324*). B) MLAV group receiving Wakulla infection (W-V) (Group 5) had a steady increase in weight, with significant weight gain observed at day 21 post-challenge (*p*= 0.0361*) compared to its control (W-C) (Group 3) receiving only the infection. C) Weight change comparisons across all groups were shown, including unvaccination dogs challenged with Arkansas wild-type (A-C) (Group 1), which steadily gained weight during the infection period. Statistical significance was measured using an unpaired *t*-test with Welch’s correction.

Vaccination significantly reduced body temperature in animals challenged with the Wakulla isolate, relative to unvaccination group receiving the same isolate infection (Fig 4). A similar improvement was also observed following vaccination in the Heartland group, but the difference between unvaccination and vaccination group animals was not statistically significant (Fig 4). Unvaccination group challenged with the Arkansas isolate showed body temperature fluctuations throughout the assessment period, with values closely resembling those of vaccination group animals challenged with the Heartland or Wakulla isolates (Fig 4).

**Figure 4:**
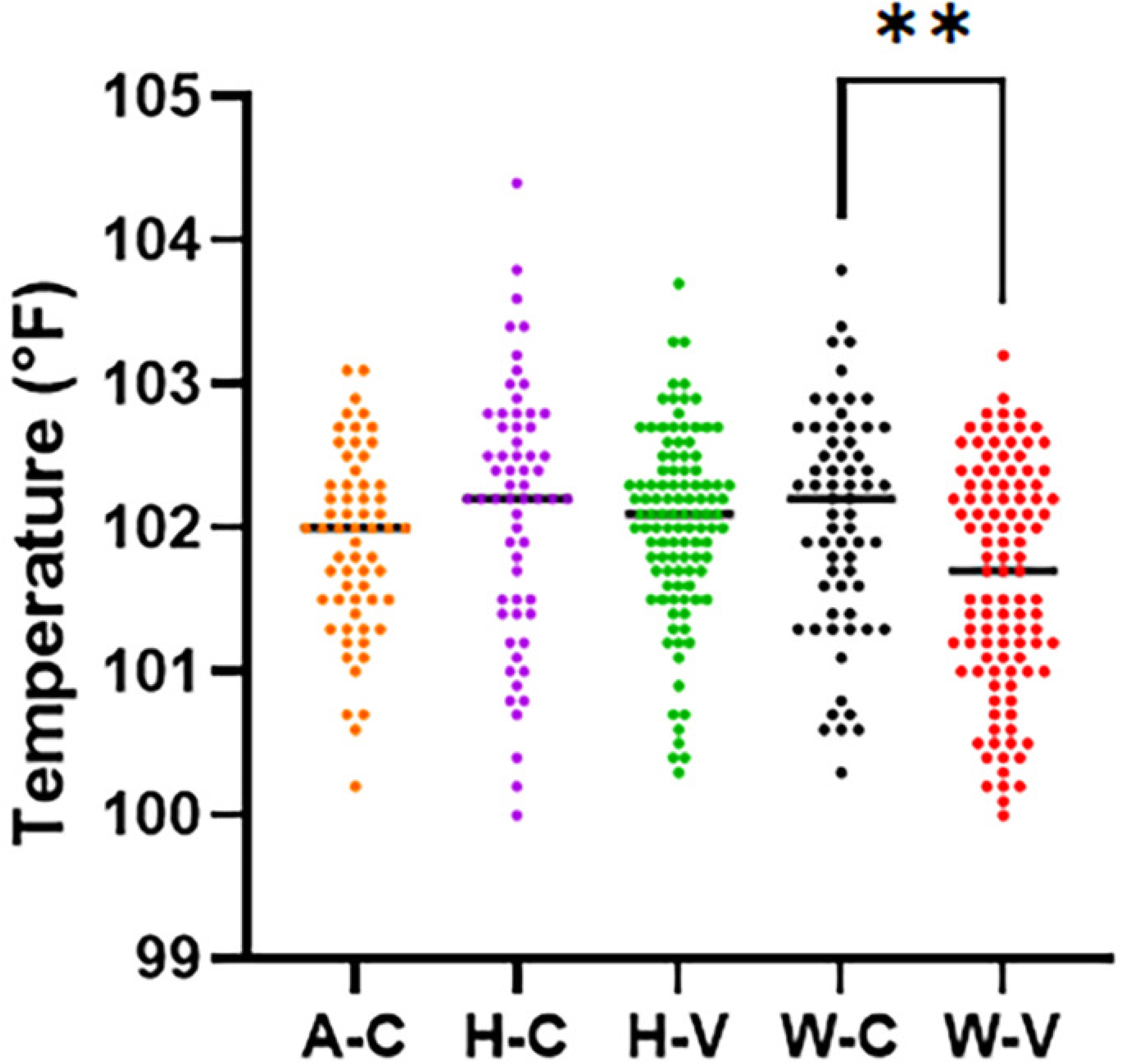
Assessment of body temperatures following vaccination and after wild-type infection challenges. Body temperature (°F) was recorded for dogs in all groups at various time points following vaccinations and after wild-type infection challenges. Unvaccination group animals challenged with Wakulla isolate (W-C) had a significant increase in body temperature (*p*=0.0064) compared to the vaccination group (W-V). While the unvaccination group receiving a Heartland infection challenge (H-C) showed a trend toward increased temperature compared to vaccination counterparts (H-V), the difference was not significant. Statistical significance was measured using ordinary one-way ANOVA.

### MLAV induced Ehrlichia-specific IgGs

An ELISA was performed to measure the *E. chaffeensis*-specific total IgG and IgG subclass antibodies: IgG1 and IgG2 following MLAV and wild-type infection challenges (Figs 5 and 6). Plasma samples collected weekly after MLAV vaccination and after wild-type infection challenges in all groups of animals were used for these analyses. Host cell-free, purified total *E. chaffeensis* antigens recovered from Arkansas, Heartland, and Wakulla were used to define the IgG responses. We observed *an E. chaffeensis-*specific total IgG response in both vaccination groups (Groups 4 and 5) by day 7 post-vaccination. The IgG response was similar regardless of the antigen used for ELISA. Although some antigen-specific variations were evident, the variations were not statistically significant (Fig 5). An *E. chaffeensis*-specific IgG response was also detectable in the unvaccination group dogs following infection challenges beginning by day 7 post-infection with all three isolates (Fig 5). IgG subclass assessment revealed a predominant IgG2 response in all dogs following vaccination and following wild-type *E*. *chaffeensis* infection challenges (Fig 6, right panel). A minimal IgG1 was detected in unvaccination group animals challenged with the Wakulla strain and when Heartland antigen was used (Fig 6, left panel).

**Figure 5:**
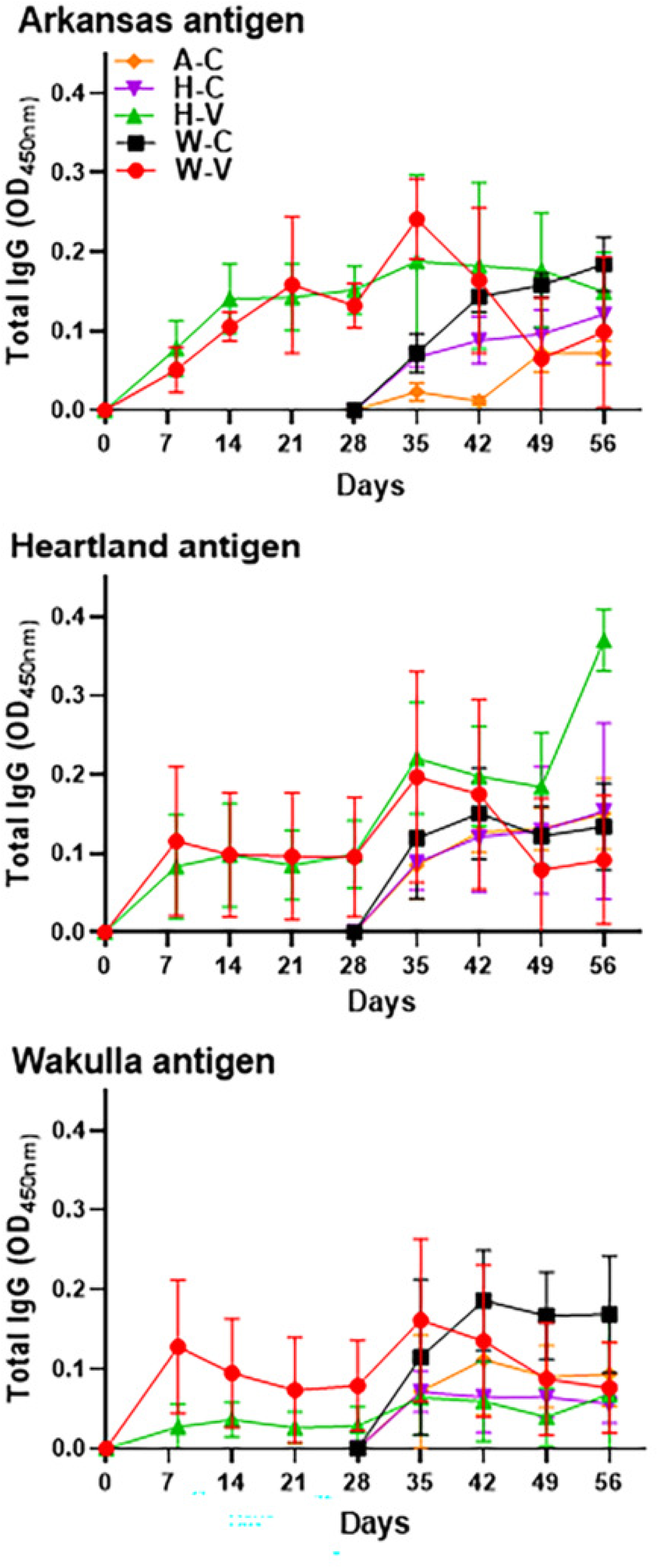
Total IgG antibody response to total *E. chaffeensis* antigens was measured by ELISA. *E. chaffeensis* antigen-specific responses were observed from day 7 post-vaccination and after wild-type infection challenges. Plasma from all dogs from no vaccination or MLAV vaccination and following virulent infection challenges were assessed over time for total IgG using antigens of Arkansas, Heartland, and Wakulla. Independent of vaccination, infection, or infection following vaccination, all dogs from all groups induced a measurable IgG response. The data represent unvaccination groups receiving wild-type Arkansas (A-C), Heartland (H-C), and Wakulla (W-C) compared to vaccination groups receiving wild-type Heartland (H-V) and Wakulla (W-V). Values represent mean OD ± SEM.

**Figure 6:**
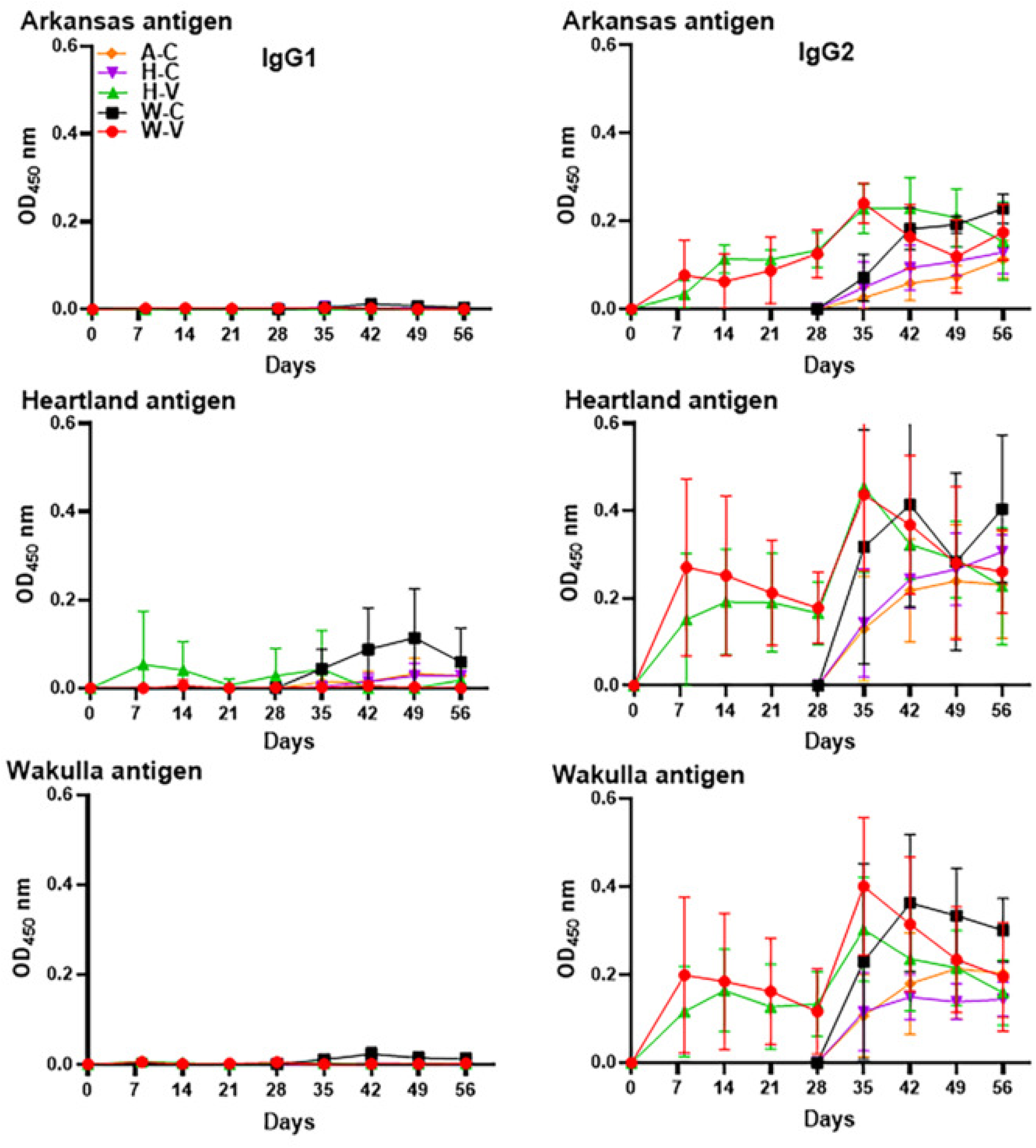
*E. chaffeensis* antigen-specific IgG subclass antibodies (IgG1 and IgG2) assessed by ELISA. IgG subclass antibody expression was measured over time post-vaccination and after infection challenges. Arkansas, Heartland, and Wakulla isolate antigens were used in the assessment. Independent of the antigen used, all vaccination group dogs induced predominantly IgG2 antibody beginning on day 7 post-vaccination and after wild-type challenges, which lasted throughout the assessment period. Similar IgG2 expression was observed in the unvaccination groups receiving wild-type infection challenges. IgG1 response was minimal to non-existent for all groups of dogs. The data represent unvaccination groups receiving wild-type Arkansas (A-C), Heartland (H-C), and Wakulla (W-C) compared to vaccination groups receiving wild-type Heartland (H-V) and Wakulla (W-V). Values represent mean OD ± SEM.

### Unvaccination group animals challenged with wild-type Heartland or Wakulla infection elicited a significant IFN-γ response at 7 days post-infection

PBMCs collected on the day before wild-type infection challenge and on days 7 and 17 post-infection challenge were measured by ELISA for IFN-γ secretion after stimulating with host cell-free Arkansas, Heartland, or Wakulla isolate antigens (Fig 7). At day 7 post-challenge, PBMCs from the two unvaccination groups challenged with wild-type Heartland or Wakulla (Groups 2 and 3) showed a significant IFN-γ response compared to PBMC from the vaccination groups assessed when using the Heartland or Wakulla antigens (Fig 7B and C), while a similar trend was observed with Arkansas isolate antigens but data were not significant, except for Wakulla infection group (Fig 7A). The IFN-γ values declined significantly by day 17 for all groups. No significant IFN-γ response was detected in the unvaccination group dogs that received an Arkansas isolate infection challenge, regardless of the antigen source for the assay (Fig 7).

**Figure 7:**
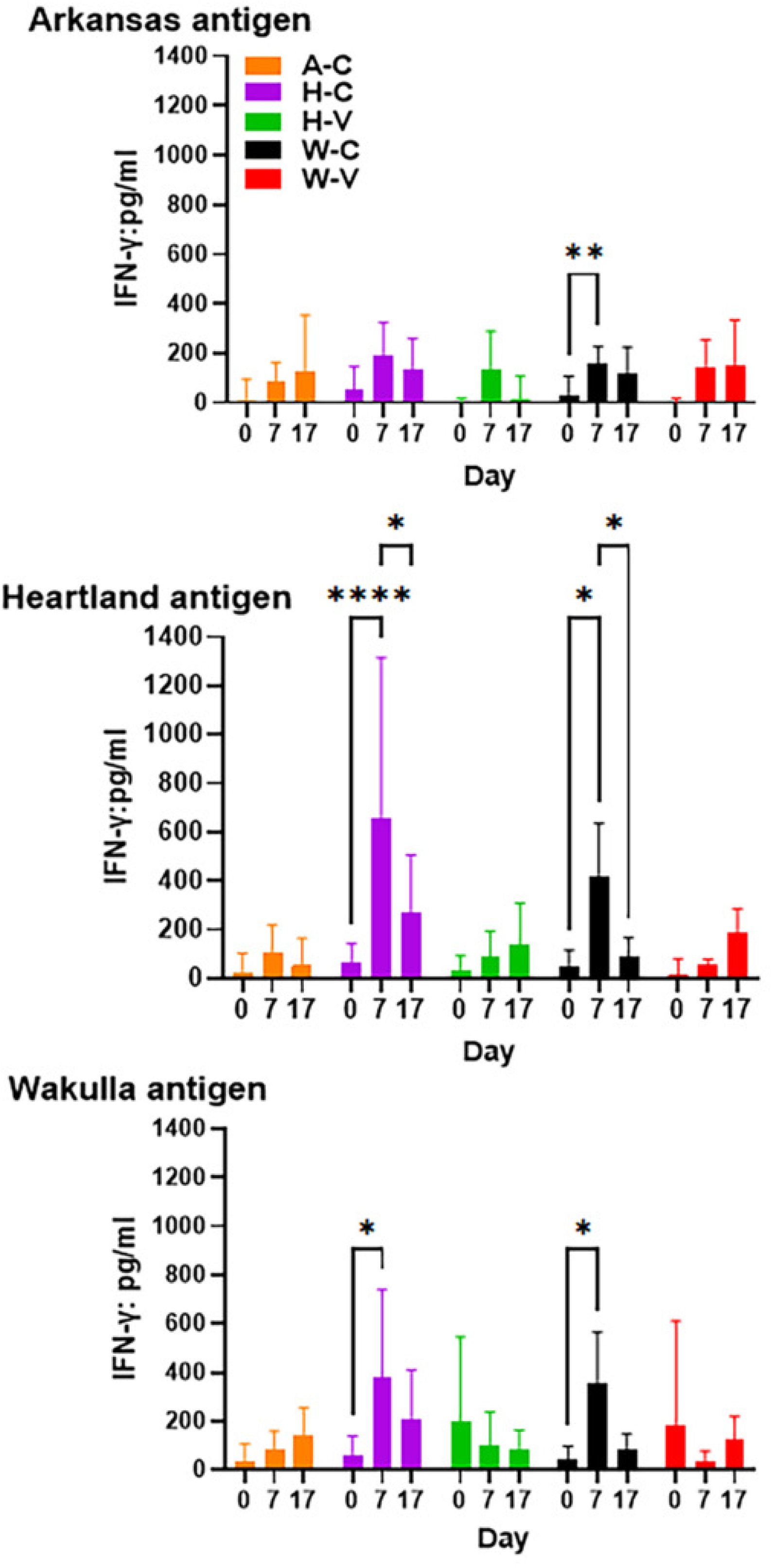
IFN-γ production in peripheral blood mononuclear cells (PBMC) collected at days 0, 7, and 17 post wild-type infections. PBMCs collected over time from all five groups of animals were stimulated with wild-type *E. chaffeensis* Arkansas (A), Heartland (B), and Wakulla (B) antigens following wild-type infections to measure IFN-γ production by ELISA. Regardless of antigen used, there was a significant increase in IFN-γ production on day 7 in the unvaccination group challenged with Wakulla wild-type using the Arkansas antigen (p=0.0035) (Fig 7A), Heartland antigen (p=0.0157) (Fig 7B), and Wakulla antigen (p=0.0394) (Fig 7C). This increase significantly declined by day 17 when the Heartland antigen (p=0.0357) was used (Fig 7B). Similarly, there was a significant increase in IFN-γ production in unvaccination group challenged with Heartland on day 7 post-infection when stimulated with Heartland antigen (p<0.0001) or Wakulla antigen (p=0.0318) (Fig 7B and 7C). This increase declined significantly by day 17 post-challenge when stimulated with Heartland antigen (p=0.0111) (Fig 7B). Statistical differences between groups were determined using a two-way ANOVA with multiple comparisons. The data represent unvaccination groups receiving wild-type Arkansas (A-C), Heartland (H-C), and Wakulla (W-C) compared to vaccination groups receiving wild-type Heartland (H-V) and Wakulla (W-V).

### Doxycycline treatment resulted in an undetectable level of systemic E. chaffeensis infection by PCR and xenodiagnosis

After the 35-day post-infection assessment period, all dogs were treated with doxycycline for one month and evaluated for systemic bacterial presence by PCR. All dogs, independent of the vaccination status, tested negative for the pathogen-specific DNA following the antibiotic treatment. We then tested infection clearance by xenodiagnosis (31); adult ticks were allowed to feed for one week on a randomly selected subset of five dogs, representing one dog per group. All ticks fed on the dogs tested negative by PCR, regardless of vaccination status.

## DISCUSSION

Human monocytic ehrlichiosis (HME) causes significant morbidity and can be life-threatening, particularly in immunocompromised individuals, the elderly, children, and organ transplant recipients (14, 34–37). While delayed diagnosis and treatment contribute to poor outcomes, genetic and phenotypic diversity among circulating *E. chaffeensis* strains also influences disease severity, contributing to severe and occasionally fatal infections in both immunocompromised and immunocompetent individuals (14, 34–37). Consequently, an effective vaccine must confer broad cross-protection across genetically diverse, virulent clinical strains.

We previously demonstrated that disrupting the phage head-to-tail connector protein gene (*phtcp*) in the *E. chaffeensis* Arkansas isolate impairs bacterial zinc and iron homeostasis and prevents persistent infection in both incidental canine and natural white-tailed deer reservoirs (18, 19). Our prior study further revealed that this protein is expressed on the bacterial membrane (38). Importantly, this *phtcp* mutant functions as an effective modified live attenuated vaccine (MLAV) in dogs, eliciting durable humoral and cellular memory that protects against homologous Arkansas challenges delivered intravenously or via tick transmission and the protection is evident for at least one year (19–21). Similar *phtcp* ortholog deletions in *E. canis* and *A. marginale* likewise serve as promising MLAV candidates in dogs and cattle, respectively (23–25), underscoring the conserved translational potential of this attenuation strategy across the *Anaplasmataceae* family.

Because human clinical isolates exhibit substantial genomic heterogeneity (26), we evaluated whether the Arkansas-derived *phtcp*-MLAV cross-protects dogs against two genetically distinct, virulent human isolates: Heartland and Wakulla. Consistent with our prior studies (29), the laboratory-adapted Arkansas isolate which has undergone nearly four decades of continuous *in vitro* passages (7, 39) causes relatively mild illness in naive dogs (19–21). In contrast, unvaccination group dogs challenged with the low-passaged Heartland or Wakulla isolates developed pronounced systemic bacteremia and overt clinical disease, including ear rash, conjunctival injection, intermittent fever, and weight losses. Notably, these clinical manifestations closely mirror pediatric and adult human HME where rash occurs in roughly 60% of cases alongside fever, anorexia, and ocular involvement (1, 40), thus reinforcing the physiological relevance of the canine host as a translational model for human ehrlichiosis.

Prior immunization with the Arkansas *phtcp*-MLAV significantly reduced systemic bacterial burdens when challwenged with the human isolates, Heartland and Wakulla and markedly attenuated the clinical disease outcomes following challenge with either one of the heterologous isolates. Interestingly, while Wakulla isolate challenged vaccination group dogs gained weight steadily throughout the study, Heartland isolate challenged vaccination group dogs experienced transient weight loss during the first two weeks post-challenge before recovering and gaining weight significantly faster than unvaccination group. These kinetic differences likely reflect subtle biological or virulence distinctions between the Heartland and Wakulla isolates in how rapidly vaccine-induced immunity contains acute infection.

Immunologically, both *phtcp*-MLAV immunization and wild-type infection elicited robust pathogen-specific IgG responses that were further boosted upon virulent challenge, regardless of the challenge isolate used. Across all groups, the humoral response was heavily skewed toward the IgG2 subclass over IgG1, a profile indicative of Th1-polarized immunity and IFN-γ involvement (41). Consistent with this, unvaccination group dogs challenged with Heartland or Wakulla exhibited pronounced spikes in IFN-γ expression during acute, uncontrolled bacteremia. Conversely, vaccination group dogs controlled systemic bacterial burden without triggering acute IFN-γ surge, suggesting that pre-existing MLAV-induced immune memory (20, 21) rapidly contained the infection while preventing excessive pro-inflammatory immunopathology. Although detailed T-cell epitope mapping was not performed here, our recent longitudinal studies demonstrate that *phtcp*-MLAV induces functional *E. chaffeensis*-specific CD4⁺ T-cell responses with having enriched within the effector-memory (CD62L⁻CD44⁺) compartment and persist for up to one year post-vaccination (20, 21). Together with cross-reactive Th1-skewed IgG2 antibodies, this durable effector-memory CD4⁺ T-cell pool likely underpins the rapid recall response against conserved antigens shared across heterologous clinical isolates.

In conclusion, our findings demonstrate that the Arkansas-derived *phtcp*-MLAV confers robust cross-protection against genetically distinct, virulent human isolates of *E. chaffeensis* in a physiologically relevant canine model. By limiting systemic bacteremia, mitigating clinical disease, and inducing durable Th1-biased immunity, this vaccine platform represents a promising One Health strategy to prevent HME in both companion animals and humans.

## ACKNOWLEDGEMENTS

This work was supported by the PHS grants #s R01AI152418, R01AI070908 and R01AI182519 from the National Institute of Allergy and Infectious Diseases, National Institutes of Health, USA.

